# Causal evidence for distinct neural control of selection precision in feature-based attention

**DOI:** 10.64898/2026.12.04.771342

**Authors:** Baoyu Wu, Ke Jia, Taosheng Liu, Mengyuan Gong

## Abstract

Selective attention is a cornerstone of adaptive behavior, enabling targets prioritization even when they differ subtly from distractors, such as a camouflaged predator. While theoretical models propose that the brain recruits attentional templates of varying precision, empirical evidence for the underlying neural mechanisms remains scarce. Most research has focused on coarse selection between distinct features, leaving it unclear whether the brain utilizes shared or specialized neural substrates to support selection at different precision levels. To address this gap, we used fMRI-navigated transcranial magnetic stimulation (TMS) to perturb key frontoparietal regions, causally dissociating their roles during feature-based attentional selection across varying precision levels (10° feature offset for fine selection vs. 90° offset for coarse selection). Our results reveal a functional dissociation in which disruption of the posterior intraparietal sulcus (pIPS) and inferior frontal junction (IFJ) selectively impaired fine-grained selection. In contrast, disruption of the anterior IPS (aIPS) and frontal eye fields (FEF) caused comparable deficits across both precision conditions. These findings suggest that the frontoparietal network does not function as a unitary control source but comprises distinct nodes that make complementary contributions to attentional selection at different levels of precision. This organization may allow the attentional system to flexibly adjust the precision of attentional control to meet the demands of dynamically changing environments.

## Introduction

Given the overwhelming influx of sensory information, the brain needs to select and prioritize a subset of sensory inputs, which relies on internal representations of task-relevant information, commonly referred to as attentional templates (Desimone & Duncan, 1995; Reynolds & Chelazzi, 2004; Carrasco, 2011). While extensive research has primarily examined coarse selection involving distinct feature dimensions or categories (e.g., attending to red among green items), natural environments frequently demand high-precision templates to resolve competition among similar alternatives. For instance, survival may depend on the fine-grained discrimination of a camouflaged predator whose features nearly overlap with the surrounding environment. Although attention is flexible and capable of both coarse and fine-grained selection, it remains unknown whether the brain recruits shared or specialized neural substrates to support selection at varying levels of precision.

While the frontoparietal network is established as a core hub for attentional control for both spatial and non-spatial selection (Buschman & Kastner, 2015; Scolari et al., 2015; Liu et al., 2019; Fiebelkorn & Kastner, 2020), identifying whether its constituent regions operate via domain-general principles or exhibit functional specialization is essential for understanding the neural mechanisms of attention. In particular, it remains unclear how this network subserves attention at varying levels of selection precision for features. Here we specifically focused on whether selecting target features from highly similar versus dissimilar distractors recruits distinct or overlapping neural substrates within the dorsal frontoparietal network.

The nature of these representational formats remains a point of contention. While traditionally the frontoparietal network is associated with representing information at a high level of abstraction, such as discrete categories or task rules (Wallis et al., 2001; Erez & Duncan, 2015), emerging evidence suggests that certain regions preserve continuous representations (Ester et al., 2016; Gong & Liu, 2020a). For instance, an early fMRI study revealed robust feature selectivity during a perception task in the posterior IPS (pIPS), whereas the anterior IPS (aIPS) and frontal eye field (FEF) respond weakly to these features (Konen & Kastner, 2008). A parallel dissociation has been observed in the context of attention tasks: target representations in pIPS and inferior frontal junction (IFJ) were modulated by feature similarity, whereas those in aIPS and FEF remained invariant (Ester et al., 2016; Gong & Liu, 2020a), likely reflecting their involvement in encoding discrete, abstract target representations (Leshinskaya & Caramazza, 2015). Taken together, these neuroimaging studies hint at distinct neural representations for different levels of feature precision, specifically, continuous feature encoding in pIPS and IFJ and categorical encoding in aIPS and FEF. However, the causal role of these neural representations in determining selection success remains largely unknown.

Here, we combined a feature-based attention task with targeted neuromodulation using transcranial magnetic stimulation (TMS). Participants were required to attend to one of two motion directions within a superimposed stimulus, where selection precision was systematically manipulated by varying the angular separation between directions (10° for fine selection vs. 90° for coarse selection). We targeted four key frontoparietal regions, pIPS, aIPS, FEF and IFJ, which are consistently implicated in feature- and object-based attentional control (Liu et al., 2011; Baldauf and Desimone, 2014; Zhang et al., 2018; Gong and Liu, 2020b; Chen et al., 2025). We hypothesized that coarse selection relies only on categorical representations (e.g., “left” vs. “right”), whereas fine selection requires both continuous details and categorical information to resolve neighboring representations (e.g., “slightly left” vs. “slightly right”). This would predict an asymmetric dissociation: disrupting regions encoding continuous representations would selectively impair fine selection, whereas disrupting categorical representations would cause a general impairment across both precision levels. Our findings provide support for these predictions, demonstrating that frontoparietal regions implement complementary, non-redundant representational formats to support multi-level attentional selection.

## Results

### Frontoparietal regions exhibit differential sensitivity to selection precision

We used a feature-based attention task in which participants were cued to attend to one of two overlapping moving dot fields and performed a speed-up detection task (Figure 1A). We manipulated selection precision by varying the angular offset between two moving directions to create a fine selection condition (10°) and a coarse selection condition (90°). This approach is consistent with previous studies that manipulated target-distractor similarity to vary selection demands (e.g., Duncan & Humphreys, 1989; Wolfe, 1994; Anderson, 2014; Kerzel, 2019). To investigate the role of different frontoparietal regions in feature-based attentional selection, we used inhibitory rTMS to examine their causal contributions in a pre- vs. post-stimulation design (Figure 1B). We calculated A’, a non-parametric measure of sensitivity (see Methods; Pollack & Norman, 1964), because this index does not require corrections when the hit rate or false alarm rate was at ceiling or floor level (1 or 0). Our findings were robust across other metrics, i.e., hit rate minus false alarm rate or d’. For simplicity, we report results based on A’ in the main text; results based on other metrics are provided in the Supplementary Information (Table S1).

**Figure 1.**
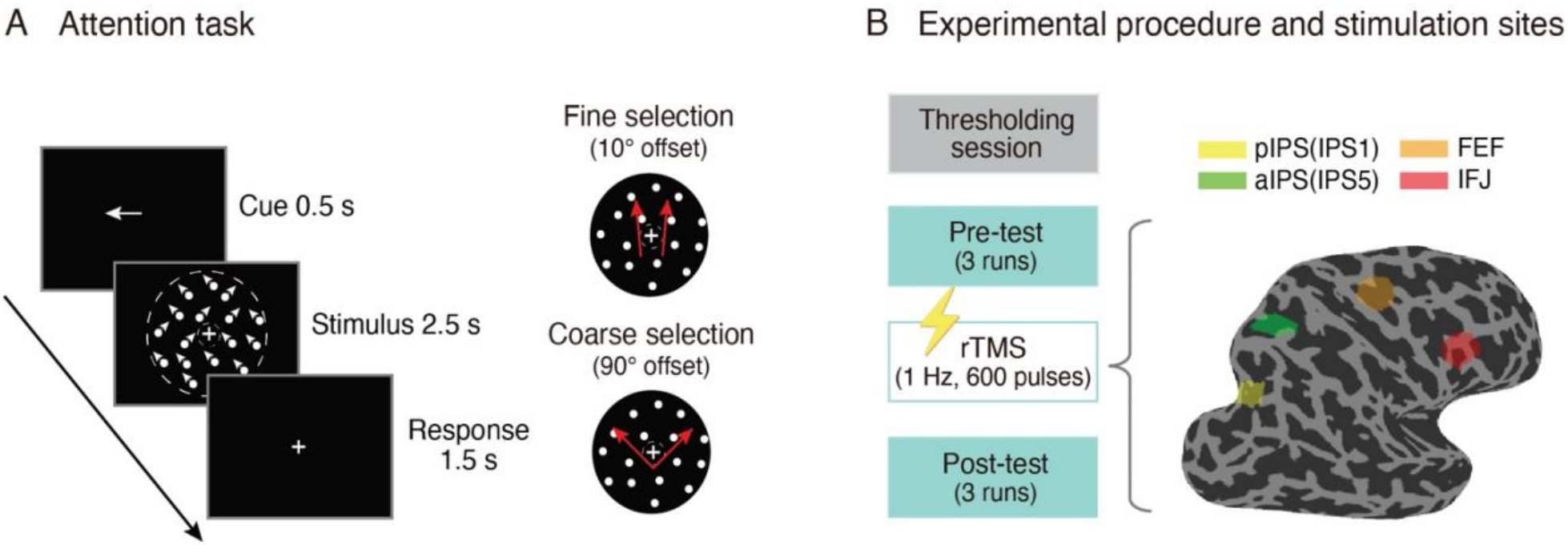
Trial sequence and experimental procedures. (A) Trial sequence of the attention task. The arrow cue indicated the attended motion direction (leftward vs. rightward) in the subsequent display, which was comprised of two superimposed moving dot fields. There were two possible angular separations between two directions: 10° and 90° (shown on the right). The depicted trial shows a cue to attend to the leftward moving direction. Both the white dashed circle and the arrows during the stimulus display are for illustration purposes only; they were not shown in the actual stimuli. (B) Experimental protocol. The schematic in the left panel illustrates the structure of a single TMS session targeting one of the four cortical sites, color-coded and shown on the cortical surface of a representative participant. These sites (pIPS/IPS1, aIPS/IPS5, FEF, and IFJ) were functionally identified for each individual in prior fMRI experiments (see Methods and Supplementary Information).

*TMS over pIPS*. rTMS over the pIPS site selectively impaired performance during the fine selection condition (10° offset) while leaving coarse selection (90° offset) unaffected (Figure 2A). This selective disruption was corroborated by a significant interaction between selection precision and stimulation period (two-way repeated-measures ANOVA, F(1,17) = 9.48, p = 0.007, η_p_^2^ = 0.358), alongside a significant main effect of stimulation period (F(1,17) = 10.70, p = 0.005, η_p_^2^ = 0.386). Post hoc comparisons revealed a significant performance decline exclusively for fine selection (t(17) = 3.80, p = 0.001, Cohen’s d = 0.896, 95% CI [0.336, 1.437]), with no reliable change for coarse selection (t(17) = 0.70, p = 0.496, Cohen’s d = 0.164, 95% CI [-0.304, 0.627]).

**Figure 2.**
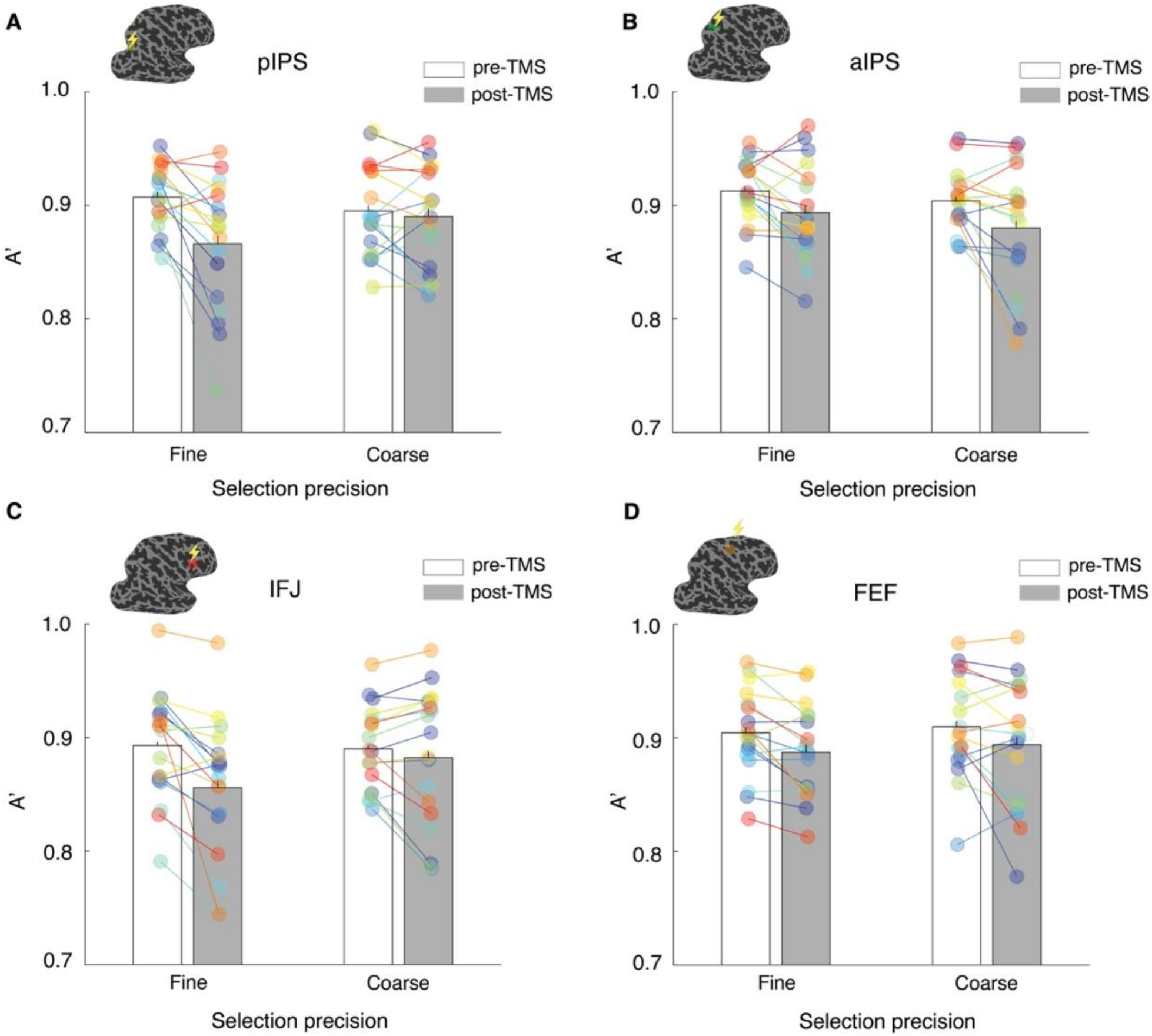
Effects of rTMS over four frontoparietal areas. Each panel presents the results for stimulation centered on (A) pIPS, (B) aIPS, (C) IFJ, and (D) FEF, as shown on the cortical surface of a representative participant. Each graph shows A’ values for each selection precision level before and after rTMS. Each colored plot represents one participant. Error bars are within-subject SEM following the method of Cousineau (2005).

*TMS over aIPS.* rTMS over the aIPS site induced a generalized impairment in attentional selectivity, regardless of selection precision (Figure 2B). A two-way repeated-measures ANOVA revealed only a significant main effect of stimulation period (F(1,17) = 11.13, p = 0.004, η_p_^2^ = 0.396), with neither a significant interaction (p = 0.683) nor a main effect of selection precision (p = 0.222). To evaluate the strength of evidence for the lack of an interaction effect in aIPS, we constructed two models: a null model that contained two main effects and a subject-level effect, and an interaction model that contained all factors of the null model, plus an interaction term between selection precision and TMS. We found moderate evidence in favor of the null model over the interaction model (BF01 = 3.12), supporting a lack of an interaction effect.

*TMS over IFJ.* rTMS over the IFJ site selectively impaired performance in the fine selection condition, leaving coarse selection intact (Figure 2C). This was supported by a significant interaction between selection precision and stimulation period (two-way repeated-measures ANOVA; F(1,17) = 8.34, p = 0.010, η_p_^2^ = 0.329), and a main effect of stimulation period (F(1,17) = 10.51, p = 0.005, η_p_ ^2^ = 0.382). Post-hoc comparisons confirmed a significant performance decline specifically for fine selection (t(17) = 3.78, p = 0.001, Cohen’s d = 0.891, 95% CI [0.332, 1.431]), with no reliable change for coarse selection (t(17) = 1.088, p = 0.292, Cohen’s d = 0.257, 95% CI [-0.217, 0.723]).

*TMS over FEF.* rTMS to the FEF site induced a generalized impairment across both coarse and fine conditions (Figure 2D), as evidenced by a main effect of stimulation period (two-way repeated-measures ANOVA; F(1,17) = 11.96, p = 0.003, η_p_^2^ = 0.413), without a significant interaction (p = 0.907). Bayesian analysis further supported this absence of interaction, showing moderate evidence for the null model (BF01 = 3.255).

Having established the patterns of TMS effects at each stimulation site, we also examined baseline performance across precision levels. Paired t-tests on A’ during the pre-TMS period revealed no statistically significant difference between coarse and fine selection at any stimulation site (pIPS: p = 0.232; aIPS: p = 0.286; IFJ: p = 0.612; FEF: p = 0.579).

Taken together, the behavioral profiles suggest that frontoparietal regions may contribute differently to attentional selection. This pattern is consistent with prior evidence linking pIPS and IFJ to continuous feature coding, and aIPS and FEF to categorical coding (Konen & Kastner, 2008; Ester et al., 2016; Gong & Liu, 2020a; Freedman et al., 2001; Leshinskaya & Caramazza, 2015).

### Cross-region comparisons of attentional sensitivity under varying selection precision

While the region-specific analyses revealed distinct effects of TMS, we directly evaluated cross-regional differences in their sensitivity to selection precision by pooling data from individual experiments. Because the stimulation sessions took place on different days and varied across participants, we first tested whether baseline performance differed across the sites. A one-way ANOVA on pre-stimulation A’ (averaged across the two selection precision conditions) revealed no significant main effect of stimulation site (F(3,68) = 0.97, p = 0.410, η_p_^2^ = 0.041). A Bayesian analysis provided moderate evidence for the null effect (BF01 = 4.879), suggesting that performance was comparable across sites before stimulation.

To maximize the use of available data given our partially overlapping samples (12 participants completed all four sessions, while 12 completed two sessions), we performed a two-way mixed effect ANOVA (2 selection precision × 4 stimulation site) on performance change as measured by A’ (pre-TMS minus post-TMS) of the full sample (Figure 3), treating selection precision as a within-subject factor and stimulation site as a between-subject factor. Note that this is a conservative approach as the majority of participants completed all sessions and we are not taking advantage of the added power of within-subject measurements for stimulation site. This analysis revealed a significant interaction effect (F(3,68) = 3.47, p = 0.021, η_p_^2^ = 0.133).

**Figure 3.**
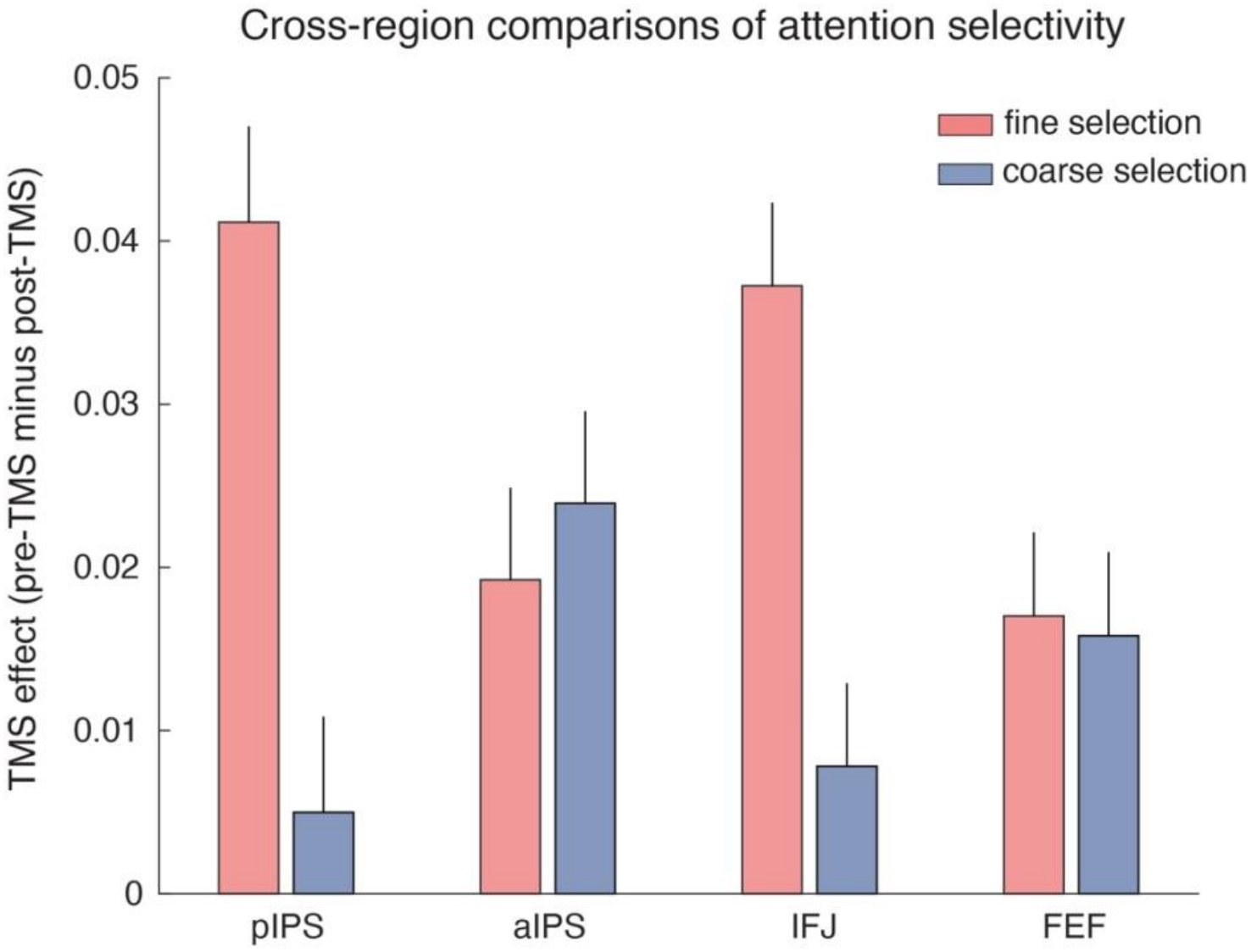
Cross-region comparisons of TMS effects for coarse and fine selection. The bars present the impairment in performance (A’) due to TMS to each stimulation site, calculated as the difference between pre-TMS and post-TMS performance. Mean and within-subject SEM (Cousineau, 2005) are plotted.

As a complementary analysis, we also examined the subset of data from the 12 participants who completed all four TMS sessions, which allowed us to treat stimulation site as a within-subject factor to increase statistical power. A two-way repeated-measures ANOVA (2 selection precision × 4 stimulation site) on performance change yielded a significant interaction effect (F(3,33) = 3.35, p = 0.031, η_p_^2^ = 0.233). Consistent with our initial findings, planned comparisons (paired t-tests, one-tailed) confirmed a stronger TMS-induced deficit for fine relative to coarse selection in pIPS (p = 0.004) and a marginal effect in IFJ (p = 0.056), while no such effects were observed in aIPS (p = 0.480) and FEF (p = 0.560). The convergence of these two complementary sets of analyses thus corroborates the results from individual experiments.

### Sham stimulation did not produce a general decline in performance

To determine whether the performance reduction following active TMS could be explained by a general change in behavioral state, such as fatigue or reduced vigilance over time, we conducted an additional experiment using sham stimulation, in which no cortical area was directly stimulated by orienting the TMS coil face 90° away from the scalp. If fatigue or other nonspecific temporal factors were responsible for the post-stimulation performance decline, a similar reduction would be expected in this experiment. However, we did not observe any performance impairment after sham TMS (Figure 4). Instead, average performance was slightly better after sham TMS. A two-way repeated-measures ANOVA on A’ revealed no significant main effect of stimulation period (p = 0.260), selection precision (p = 0.674), or their interaction (p = 0.585). Bayesian repeated-measures ANOVA further provided evidence against a main effect of stimulation period (BFexcl = 2.70), selection precision (BFexcl = 2.31) or an interaction (BFexcl = 6.51). These results suggest that the impaired performance observed following active TMS conditions is unlikely to reflect fatigue or other nonspecific temporal changes in behavioral state.

**Figure 4.**
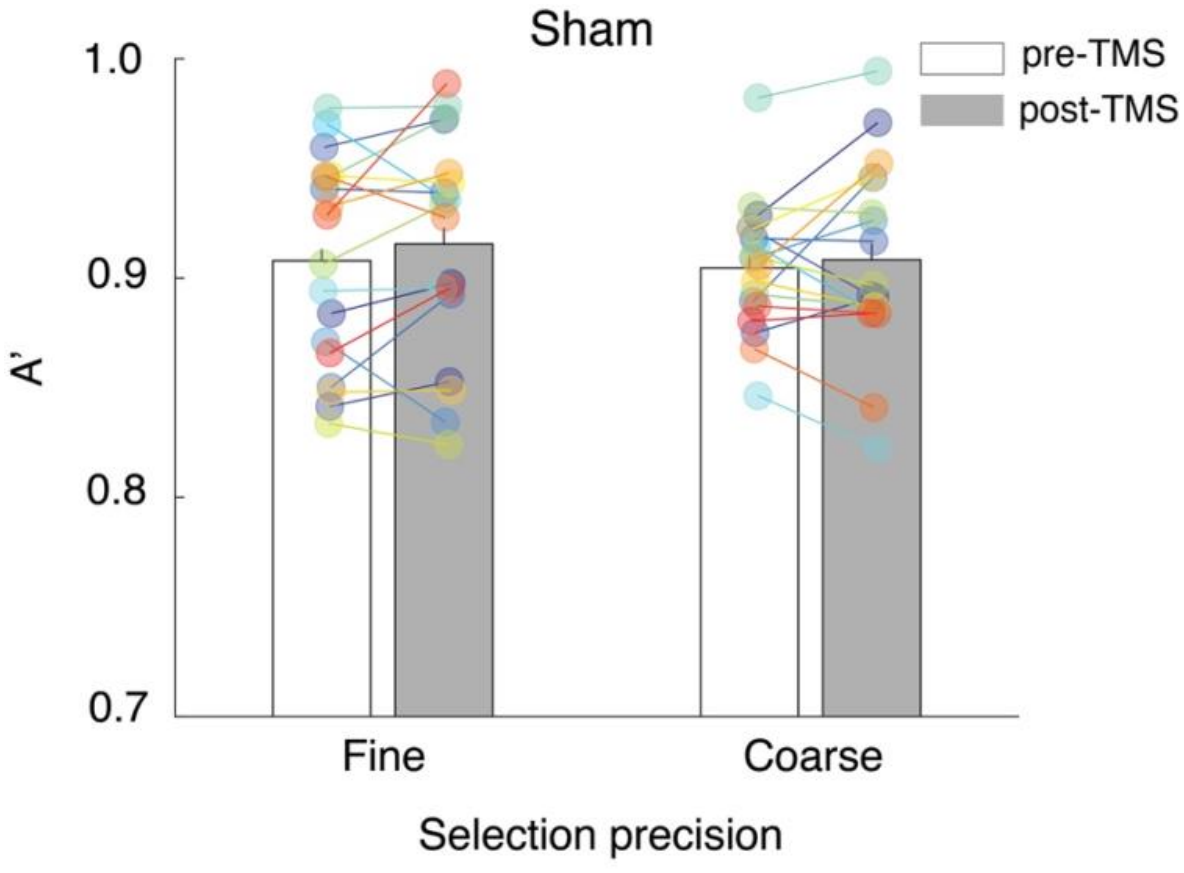
Results of the sham TMS experiment. Plotting conventions are the same as those in Figure 2.

## Discussion

The present study reveals a functional dissociation within the frontoparietal network in controlling the precision of attentional selection. Using fMRI-navigated rTMS, we found that disrupting pIPS and IFJ selectively impaired fine selection while sparing coarse selection. In contrast, disruption of aIPS and FEF resulted in a generalized performance impairment across both fine and coarse selection. Sham stimulation further demonstrates that the observed performance impairment cannot be attributed to nonspecific effects such as fatigue or elapsed time. These findings suggest that the frontoparietal network is composed of regions with specialized roles in feature-based attention.

We propose that these divergent TMS effects may reflect distinct representational formats across frontoparietal regions. Specifically, the selective deficits observed following pIPS and IFJ disruption point to a continuous coding scheme consistent with prior neuroimaging evidence of feature-selective tuning in these regions (Ester et al., 2016; Gong & Liu, 2020a). During fine selection, high target-distractor similarity entails substantial representational overlap between neural populations. TMS likely reduces the signal-to-noise ratio within these tuned populations (Siebner et al., 2009), rendering closely adjacent features indistinguishable. During coarse selection, however, target and distractor representations are widely separated in feature space. The neural signals thus remain sufficiently discriminable despite TMS-induced interference, rendering coarse selection immune to the disruption of continuous coding. In contrast, the general impairments observed after aIPS and FEF disruption are consistent with a greater reliance on a discrete, categorical coding scheme (Konen & Kastner, 2008; Ester et al., 2016; Gong & Liu, 2020a). Because categorical information serves as a shared foundation for both coarse selection (e.g., “leftward” vs. “rightward”) and fine selection (e.g., “slightly leftward” vs. “slightly rightward”), disrupting these categorical codes can induce an overall performance deficit. This interpretation aligns with a recent theoretical framework positing categorization as a fundamental brain operation (Barrett & Miller, 2026), suggesting that categorical information may contribute to selection at different levels of precision.

Our findings align with and extend previous neuroimaging evidence regarding the functional topography of the IPS. Prior findings have suggested a posterior-to-anterior gradient, where pIPS responds selectively to stimulus properties, while aIPS exhibits significantly weaker sensitivity (Konen & Kastner, 2008; Ester et al., 2016; Gong & Liu, 2020a). This functional specialization may be related to their distinct connectivity profiles: pIPS is more connected to early visual regions, whereas aIPS maintains stronger coupling with the prefrontal cortex (Bray et al., 2013). Beyond these correlational insights, our study also provides a new perspective for interpreting previous TMS results. For example, a previous study reported behavioral impairments following stimulation of aIPS, but not pIPS, during a feature-guided visual search task and concluded that aIPS, but not pIPS, supports feature selection (Schenkluhn et al., 2008). This study employed highly distinct color cues, mirroring our coarse selection condition, and its findings are consistent with our results regarding the role of aIPS. However, we also revealed a necessary and previously overlooked role for pIPS in maintaining high-precision attentional templates. Our findings suggest that while aIPS may govern feature selection based on discrete categories, the pIPS may be indispensable when the task demands fine-grained selection.

The IFJ and FEF effects can be considered in the context of their distinct functional and connectivity profiles: the IFJ is preferentially coupled with ventral-stream regions involved in feature and object processing, whereas the FEF is more strongly associated with dorsal-stream regions involved in spatial processing (Soyuhos & Baldauf, 2023; Bedini & Baldauf, 2021; Bedini et al., 2023, 2026), suggesting that prefrontal regions are differentially embedded in visual processing networks. Our findings complement this framework by suggesting that these regions may also differ in the precision of representations. In particular, the IFJ has been implicated in attentional selection (Liu et al., 2011; Liu & Hou, 2013; Baldauf & Desimone, 2014; Meyyappan et al., 2021), working memory (Zanto et al., 2011), preparation and updating of task goals (Muhle-Karbe et al., 2014; Muhle-Karbe et al., 2017), and learning-dependent cognitive control (Muhle-Karbe et al., 2018). Coactivation-based parcellation also identified IFJ as a distinct functional unit of the lateral prefrontal cortex (Muhle-Karbe et al., 2016). In the domain of visual attention, human and monkey studies also suggest that IFJ has a specific role of providing top-down signals that modulate feature and object processing in visual cortex (Baldauf & Desimone, 2014; Bichot et al., 2015; Zhang et al., 2018). Together with previous fMRI findings implicating the IFJ in the fine-tuning of target representations (Ester et al., 2016; Gong & Liu, 2020a), our findings thus suggest that the IFJ may help configure and implement precise, feature-specific attentional control when target and nontarget features are similar. By contrast, the FEF has traditionally been viewed as an oculomotor structure that is intimately involved in spatial attention (Paus, 1996; Martinez-Trujillo, 2022). Our finding that FEF stimulation affected both fine and coarse selection suggests that this region also contributes to feature-based attention, consistent with previous human TMS studies showing that the right FEF modulates attention to distinctive features (Hung et al., 2011; Chen et al., 2018; Heinen et al., 2014), and animal studies showing that FEF neurons can acquire feature selectivity after practice (Bichot et al., 1996; Peng et al., 2008).

Our findings provide a potential neural implementation for the emerging view that attentional guidance relies on multiple versions of templates operating at different levels of precision (Wolfe, 2021; Yu et al., 2023). Behavioral research has shown that attentional control does not always utilize a fine-grained “target template”; instead, it often recruits a coarser “guiding template” for initial localization of the target (Anderson, 2014; Kerzel et al., 2019; Yu et al., 2022; Chen et al., 2025). While target information is distributed across multiple cortical areas, it has remained unclear how different precision levels of these representations are utilized for selection. Our results advance current theoretical models by suggesting a spatial and functional dissociation within the frontoparietal network. These findings reveal a flexible, demand-driven hierarchy that optimizes the balance between representational precision and cognitive effort. Future work should leverage high-resolution neuroimaging (Jia et al., 2021; Jia et al., 2023; Jia et al., 2024) to directly map how feature-selective tuning profiles within these regions transform to meet the precision demands of attentional selection.

Although our interpretation based on representational format is consistent with neuroimaging evidence (Konen & Kastner, 2008; Leshinskaya & Caramazza, 2015; Ester et al., 2016; Gong & Liu, 2020a), neural representations were not directly measured in the present study. We varied target–distractor similarity to manipulate selection precision, an approach commonly used in the literature (Duncan & Humphreys, 1989; Wolfe, 1994; Navalpakkam & Itti, 2007; Geng et al., 2017; Liu et al., 2023). Greater similarity increases stimulus competition that likely requires more precise or selectively tuned attentional templates (Geng et al., 2017; Liu et al., 2023). The selective effects of pIPS and IFJ disruption during fine selection may therefore reflect contributions of the processes that tune attentional templates due to stimulus competition, which are compatible with our representational account. The effects of aIPS and FEF disruption are consistent with a role in selection across levels of precision, supported by previous TMS studies implicating aIPS in feature-based selection (Schenkluhn et al., 2008), and a role of FEF in modulating visual cortical activity in a feature-dependent manner (Heinen et al., 2014). Despite this converging evidence, we agree that our results cannot exclude contributions from broader processes, such as goal maintenance or sustained attention, as an alternative interpretation of the TMS effects in aIPS and FEF. In addition, because eye position was not monitored, we cannot exclude an oculomotor contribution to the FEF effects, although our prior studies using similar paradigm and stimuli have reported generally stable fixation (Gong & Liu, 2020a, 2020b; Gong, Chen, & Liu, 2022), and studies applying TMS to FEF have reported mixed effects on saccade latency (Nyffeler et al., 2006; Gurel et al., 2018). Future studies combining TMS with eye tracking could directly assess this potential contribution.

In conclusion, our study provides causal evidence for a functional dissociation within the frontoparietal network, revealing that these regions are specialized according to the precision demands of feature-based selection. These findings provide an update to the traditional view of the frontoparietal network as a source of generic attentional control (Corbetta & Shulman, 2002; Duncan, 2010), by demonstrating that target representations are maintained with varying levels of precision across different frontoparietal regions.

## Materials and Methods

### Participants

A total of thirty-four individuals (17 females; mean age = 24.93 ± 3.08 years) participated in the study, including one author (M.G.) and 13 students from Michigan State University (East Lansing, USA) and 20 students from Zhejiang University (Hangzhou, China). We used G*Power (Faul et al., 2007) to estimate the sample size required to detect an interaction in a mixed design with one between-subjects factor (four levels) and one within-subjects factor (two levels). Assuming a medium interaction effect (Cohen’s *f* = 0.25) and α = .05, the analysis indicated that 72 participants (18 per group) were required to achieve approximately 95% power. Each active TMS site included 18 participants. Of these, 12 participants completed all four active TMS sessions targeting the two parietal (pIPS and aIPS) and two frontal (FEF and IFJ) regions. An additional 12 participants were assigned to either the parietal or the frontal sessions (6 assigned to the parietal regions and 6 to the frontal regions). The sham TMS condition included 18 participants. Of these, eight also completed two active TMS sessions, and the remaining 10 participated only in the sham condition.

All participants were neurologically intact, had normal or corrected-to-normal vision, and were right-handed. All participants had participated in prior fMRI studies which allowed us to define cortical areas for TMS targeting (see Supplementary Material). The sample size was determined based on established protocols in similar attentional studies (Baldauf & Desimone, 2014; Guo, Preston, Das, Giesbrecht, & Eckstein, 2012; Liu & Hou, 2013; Jigo, Gong, & Liu, 2018; Gong & Liu, 2020a). The study protocols were approved by the Institutional Review Boards at Michigan State University (LEGACY08-211) and Zhejiang University (2020-06-001), and participants were compensated for their participation.

### Stimuli and Apparatus

Visual stimuli were generated using MGL (Gardner et al., 2018), a set of custom OpenGL libraries implemented in MATLAB (The Mathworks, Natick, MA). The stimulus consisted of an annulus (inner radius: 1.5°; outer radius: 6°) against a black background. Within this aperture, two superimposed dot fields (dot size: 0.1°; density: 2.5 dots/degree^2^) moved in two different directions. One of the dot fields moved along the leftward direction, while the other one moved along the rightward direction. To maintain constant density, when a dot moved out of the aperture, it was wrapped around to reappear from the opposite side along its motion direction. The stimuli were presented on an LCD monitor (resolution: 1024 × 768, refresh rate: 60 Hz) at a 60 cm viewing distance. Participants’ heads were stabilized by a chin rest during the experiment. While the exact computer and monitor hardware differed between the two study sites (East Lansing and Hangzhou), the visual display quality was closely matched and appeared identical.

### Experimental Task and Procedure

The feature-based attention task employed a cued speed-up detection paradigm (Figure 1A). Each trial began with a 0.5-s central cue (arrowhead) indicating the attended direction (left or right). This was followed by a 2.5-s stimulus period, during which two overlapping dot fields moved continuously in directions symmetrically offset from the vertical upward axis. We manipulated selection precision by varying the angular offset between the two motion directions: ±5° (10° total offset) in the fine selection condition and ±45° (90° total offset) in the coarse selection condition. The two precision conditions were randomly interleaved across trials. At a randomly selected onset between 1.0 and 2.3 s after the appearance of the dot fields, one of the fields underwent a brief speed increment for 0.2 s. The timing of the speed-ups was independently determined for each field, with only one field undergoing a speed-up per trial. The dots moving in the cued direction increased in speed on 50% of trials. On the remaining trials, only the uncued dots increased in speed. Participants were instructed to report whether the speed-up occurred in the cued direction or not via button press, after the stimulus disappeared. A response was defined as a hit if it followed a speed-up in the attended (cued) direction, whereas it was classified as a false alarm if it followed a speed-up in the unattended (uncued) direction. Each participant completed three blocks of attention task (60 trials per block) both before and after TMS. Thus, for each selection precision condition (10° or 90° offset) at each stimulation period (pre-TMS or post-TMS), the speed-up target was presented on 45 trials in the attended direction and 45 trials in the unattended direction. Participants completed two experimental sessions on separate days: an initial thresholding session followed by a TMS session. During thresholding, participants performed at least two runs of the attention task to titrate the speed-up magnitude to a 75% accuracy level. This was done separately for two levels of selection precision, manipulated via angular offset between two dot fields (10° and 90°). These individualized thresholds were subsequently applied during TMS sessions to equate task difficulty across precision levels. For participants completing multiple experiments, only one full thresholding session was required. To minimize differences in task difficulty across sessions, participants completed a brief practice block at the beginning of each session to check whether their thresholds remained appropriate; thresholds were re-estimated when necessary. Because not all participants completed all four sessions, session order was separately balanced within parietal and frontal stimulation sites. The interval between sessions ranged from 1 day to 62 days (mean: ∼16 days), with a minimum of 24 hours.

### TMS protocol

Across four experiments, we targeted four cortical regions in the right hemisphere in the parietal and frontal cortex using neuronavigated TMS. The right hemisphere was chosen based on established evidence of its dominance in attentional control (Zanto et al., 2010; Zhang et al., 2018; Meyyappan et al., 2021). In addition, we included the sham TMS experiment as a control experiment. Following our previous work (Gong, Chen & Liu, 2022; Chen et al., 2025; Dai et al., unpublished data), target regions of interest (ROIs) were functionally localized using a combination of structural, retinotopic, and task-based fMRI data acquired for each individual participant (see Supplementary Information for further details on fMRI data acquisition and analysis). All ROIs were defined in each participant’s native space.

#### Definition of parietal ROIs

Retinotopic mapping using rotating wedges was performed to delineate topographic areas along the IPS. Participants completed two to four runs of rotating wedges (i.e., clockwise and counterclockwise) to map the polar angle (DeYoe et al., 1996; Engel, 1997; Sereno et al., 1995). Boundaries between adjacent visual areas were identified based on phase reversals in the polar-angle maps. Phase maps were visualized on computationally flattened representations of the cortical surface generated from the high-resolution anatomical image using FreeSurfer (http://surfer.nmr.mgh.harvard.edu) and custom Matlab code. Based on these retinotopic maps, we identified topographic areas along the IPS, IPS1 to IPS5, and delineated the pIPS (IPS1) and aIPS (IPS5) as stimulation sites.

#### Definition of frontal ROIs

The attention tasks, in which participants were cued to attend to one of the superimposed features, were used to identify the frontal ROIs activated. Participants were instructed to attend to one of two superimposed stimulus features (motion directions, see Gong, Chen & Liu, 2022; orientations, see Chen et al., 2025; or colors, Dai et al., unpublished data). This task shares key features with the present experiment, including a cue indicating the relevant target feature followed by a delay and a compound stimulus display. Following previous work (Gardner et al., 2005; Liu et al., 2011), we used a deconvolution approach by fitting each voxel’s time series with a general linear model whose regressors contained attentional conditions.

For each voxel, we computed a goodness-of-fit measure (r^2^ value), corresponding to the amount of variance explained by the deconvolution model (Gardner et al., 2005). The r^2^ value represents the degree to which the voxel’s time series is correlated with the task events, regardless of any differential responses among conditions. The statistical significance of the r^2^ value was evaluated by a permutation test (Nichols & Holmes, 2002) that repeated the deconvolution analysis with shuffled trial labels. The task-related activation (as indexed by r^2^ value) was considered together with individual anatomical criteria to define FEF, located in the vicinity of the precentral sulcus and superior frontal sulcus, and IFJ, located near the intersection of the inferior frontal sulcus and the inferior portion of the precentral sulcus.

#### fMRI-guided TMS

For each participant, the ROI was overlaid on the corresponding T1-weighted anatomical MR image, with the visually determined centroid (defined ROIs centered on voxels with maximal r^2^ values) serving as the stimulation site. We used frameless stereotaxy (Brainsight 2, Rogue Research, Montreal, Canada) in conjunction with a Polaris infrared positioning system (Northern Digital, Waterloo, Canada) to precisely place the coil over the stimulation site (the same equipment was used in East Lansing and Hangzhou). The coil handle was positioned 45° from the midsagittal axis. Low-frequency rTMS (1 Hz, 600 pulses) was delivered for 10 minutes using a Magstim Rapid^2^ stimulator equipped with a Magstim double 70 mm air film coil (The Magstim Company, Whitland, UK). Stimulation intensity was not individually adjusted but set at a fixed intensity of 70% of maximum stimulator output across participants and stimulation sites. We did not use motor threshold to determine stimulation intensity because it is not necessarily a reliable index of cortical excitability in non-motor regions (Stewart et al., 2001; Robertson et al., 2003). Instead, this intensity was selected based on previous studies reporting attentional and cognitive effects of TMS at comparable stimulation intensities over both the parietal cortex (Hilgetag et al., 2001; Schenkluhn et al., 2008; Jigo et al., 2018) and frontal regions (Zanto et al., 2011; Esterman et al., 2015; Muhle-Karbe et al., 2018). Using a fixed intensity also avoided the additional time required for individual intensity calibration, thereby limiting the duration of experimental sessions and the total number of TMS pulses delivered to each participant. During TMS, the Brainsight neuronavigation system provided real-time feedback, ensuring that the coil positioning crosshair fell within a 3 mm boundary limit throughout stimulation.

#### Sham TMS

During sham TMS, the coil was centered on the mid-sagittal plane but its face was rotated 90° away from the subject’s head; thus, no cortical area received any direct stimulation. The remaining procedures were the same as those used for active TMS.

### Data analysis

We excluded trials with no response or response within 200 ms after the speed-up onset (1.0% ± 2.3%). Performance was calculated using A’ (Pollack & Norman, 1964), a non-parametric measure of sensitivity. We preferred A’ over d’ because zero false alarm rates occurred in a portion of participant-by-session-by-condition cells (∼35%), which yield infinite z-scores. Although “correction” methods exist, they are somewhat arbitrary and may distort the results (Stanislaw & Todorov, 1999). A′ does not rely on z-transformation and therefore accommodates zero false-alarm rates without such corrections. The formula is given below:

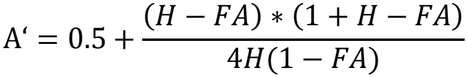

As complementary analyses, we also examined other indices (e.g., hit rate minus false alarm rate and d′) and obtained converging results. Details are provided in the Supplementary Information. To compare the TMS effects across selection precisions, we performed two-way repeated-measures ANOVAs (selection precision: fine vs. coarse × stimulation period: pre-TMS vs. post-TMS) on task performance, separately for each stimulation site. Furthermore, to evaluate the strength of evidence for the lack of significant effects, we conducted Bayesian analyses (Wagenmakers, 2007) implemented in JASP Version 0.17.1 (JASP Team, 2023). We reported Bayes factors (BF01) to provide evidence in favor of the null hypothesis if it was greater than 3. Additionally, we used Bayesian repeated-measures ANOVA and computed the exclusion Bayes factors (BFexcl) to assess the evidence for excluding specific effects across all models in the sham TMS experiment. All statistical analyses were performed in MATLAB and JASP software.

## Acknowledgments

This work was supported by Fundamental Research Funds for the Central Universities (226-2024-00118) at Zhejiang University, Zhejiang Key Laboratory of Neurocognitive Development and Mental Health (Grant No. 2025E10037) to M.G. and the National Institutes of Health (R01EY032071) to T.L.

## Conflicts of interest/Competing interests

The authors declare no competing interests.

## Ethics approval

This study was approved by the Institutional Review Boards at Michigan State University and Zhejiang University.

## Consent to participate

All participants provided written informed consent.

## Open practices statement

All data, analysis and task codes used in this study have been made publicly available via the Open Science Framework at https://osf.io/7gh6m/overview

## Notes

### Competing Interest Statement

The authors have declared no competing interest.

## References

Anderson, B. A. (2014). On the precision of goal-directed attentional selection. Journal of Experimental Psychology: Human Perception and Performance, 40(5), 1755–1762.

Baldauf, D., & Desimone, R. (2014). Neural mechanisms of object-based attention. Science, 344(6182), 424–427.

Barrett, L. F., & Miller, E. K. (2026). Categorization is ‘baked’ into the brain. Nature Reviews Neuroscience, 27(6), 435–456.

Bedini, M., & Baldauf, D. (2021). Structure, function and connectivity fingerprints of the frontal eye field versus the inferior frontal junction: A comprehensive comparison. European Journal of Neuroscience, 54(4), 5462–5506.

Bedini, M., Olivetti, E., Avesani, P., & Baldauf, D. (2023). Accurate localization and coactivation profiles of the frontal eye field and inferior frontal junction: An ALE and MACM fMRI meta-analysis. Brain Structure and Function, 228(3–4), 997–1017.

Bedini, M., Olivetti, E., Avesani, P., & Baldauf, D. (2026). Surface-based tractography uncovers ‘what’ and ‘where’ pathways in prefrontal cortex. Cortex, 199, 129–144.

Bichot, N. P., Heard, M. T., DeGennaro, E. M., & Desimone, R. (2015). A source for feature-based attention in the prefrontal cortex. Neuron, 88(4), 832–844.

Bichot, N. P., Schall, J. D., & Thompson, K. G. (1996). Visual feature selectivity in frontal eye fields induced by experience in mature macaques. Nature, 381(6584), 697–699.

Bray, S., Arnold, A. E. G. F., Iaria, G., & MacQueen, G. (2013). Structural connectivity of visuotopic intraparietal sulcus. NeuroImage, 82, 137–145.

Buschman, T. J., & Kastner, S. (2015). From behavior to neural dynamics: An integrated theory of attention. Neuron, 88(1), 127–144.

Carrasco, M. (2011). Visual attention: The past 25 years. Vision Research, 51(13), 1484–1525.

Chen, X., Jin, J.-N., Xiang, F., Liu, Z.-P., & Yin, T. (2018). Frontal eye field involvement in color and motion feature-based attention: Single-pulse transcranial magnetic stimulation. Frontiers in Human Neuroscience, 12, 390.

Chen, Y., Liu, T., Jia, K., Theeuwes, J., & Gong, M. (2025). Dual-format attentional template during preparation in human visual cortex. eLife, 13, RP103425.

Corbetta, M., & Shulman, G. L. (2002). Control of goal-directed and stimulus-driven attention in the brain. Nature Reviews Neuroscience, 3(3), 201–215.

Cousineau, D. (2005). Confidence intervals in within-subject designs: A simpler solution to Loftus and Masson’s method. Tutorials in Quantitative Methods for Psychology, 1(1), 42–45.

Desimone, R., & Duncan, J. (1995). Neural mechanisms of selective visual attention. Annual Review of Neuroscience, 18(1), 193–222.

DeYoe, E. A., Carman, G. J., Bandettini, P., Glickman, S., Wieser, J., Cox, R., Miller, D., & Neitz, J. (1996). Mapping striate and extrastriate visual areas in human cerebral cortex. Proceedings of the National Academy of Sciences, 93(6), 2382–2386.

Duncan, J. (2010). The multiple-demand (MD) system of the primate brain: Mental programs for intelligent behaviour. Trends in Cognitive Sciences, 14(4), 172–179.

Duncan, J., & Humphreys, G. W. (1989). Visual search and stimulus similarity. Psychological Review, 96(3), 433–458.

Engel, S. A., Glover, G. H., & Wandell, B. A. (1997). Retinotopic organization in human visual cortex and the spatial precision of functional MRI. Cerebral Cortex, 7(2), 181–192.

Erez, Y., & Duncan, J. (2015). Discrimination of visual categories based on behavioral relevance in widespread regions of frontoparietal cortex. Journal of Neuroscience, 35(36), 12383– 12393.

Ester, E. F., Sutterer, D. W., Serences, J. T., & Awh, E. (2016). Feature-selective attentional modulations in human frontoparietal cortex. Journal of Neuroscience, 36(31), 8188– 8199.

Esterman, M., Liu, G., Okabe, H., Reagan, A., Thai, M., & DeGutis, J. (2015). Frontal eye field involvement in sustaining visual attention: Evidence from transcranial magnetic stimulation. NeuroImage, 111, 542–548.

Faul, F., Erdfelder, E., Lang, A.-G., & Buchner, A. (2007). G*Power 3: A flexible statistical power analysis program for the social, behavioral, and biomedical sciences. Behavior Research Methods, 39(2), 175–191.

Fiebelkorn, I. C., & Kastner, S. (2020). Functional specialization in the attention network. Annual Review of Psychology, 71(1), 221–249.

Freedman, D. J., Riesenhuber, M., Poggio, T., & Miller, E. K. (2001). Categorical representation of visual stimuli in the primate prefrontal cortex. Science, 291(5502), 312–316.

Gardner, J. L., Merriam, E. P., Schluppeck, D., & Larsson, J. (2018). MGL: Visual psychophysics stimuli and experimental design package (Version 2.0) [Computer software]. Zenodo.

Gardner, J. L., Sun, P., Waggoner, R. A., Ueno, K., Tanaka, K., & Cheng, K. (2005). Contrast adaptation and representation in human early visual cortex. Neuron, 47(4), 607–620.

Geng, J. J., DiQuattro, N. E., & Helm, J. (2017). Distractor probability changes the shape of the attentional template. Journal of Experimental Psychology: Human Perception and Performance, 43(12), 1993–2007.

Gong, M., Chen, Y., & Liu, T. (2022). Preparatory attention to visual features primarily relies on non-sensory representation. Scientific Reports, 12(1), 21726.

Gong, M., & Liu, T. (2020a). Biased neural representation of feature-based attention in the human frontoparietal network. Journal of Neuroscience, 40(43), 8386–8395.

Gong, M., & Liu, T. (2020b). Continuous and discrete representations of feature-based attentional priority in human frontoparietal network. Cognitive Neuroscience, 11(1–2), 47–59.

Guo, F., Preston, T. J., Das, K., Giesbrecht, B., & Eckstein, M. P. (2012). Feature-independent neural coding of target detection during search of natural scenes. Journal of Neuroscience, 32(28), 9499–9510.

Gurel, S. C., Castelo-Branco, M., Sack, A. T., & Duecker, F. (2018). Assessing the functional role of frontal eye fields in voluntary and reflexive saccades using continuous theta burst stimulation. Frontiers in Neuroscience, 12, 944.

Heinen, K., Feredoes, E., Weiskopf, N., Ruff, C. C., & Driver, J. (2014). Direct evidence for attention-dependent influences of the frontal eye-fields on feature-responsive visual cortex. Cerebral Cortex, 24(11), 2815–2821.

Hilgetag, C. C., Théoret, H., & Pascual-Leone, A. (2001). Enhanced visual spatial attention ipsilateral to rTMS-induced ’virtual lesions’ of human parietal cortex. Nature Neuroscience, 4(9), 953–957.

Hung, J., Driver, J., & Walsh, V. (2011). Visual selection and the human frontal eye fields: Effects of frontal transcranial magnetic stimulation on partial report analyzed by Bundesen’s theory of visual attention. Journal of Neuroscience, 31(44), 15904–15913.

JASP Team. (2023). JASP (Version 0.17.1) [Computer software].

Jia, K., Goebel, R., & Kourtzi, Z. (2023). Ultra-high field imaging of human visual cognition. Annual Review of Vision Science, 9(1), 479–500.

Jia, K., Wang, M., Steinwurzel, C., Ziminski, J. J., Xi, Y., Emir, U., & Kourtzi, Z. (2024). Recurrent inhibition refines mental templates to optimize perceptual decisions. Science Advances, 10(31), eado7378.

Jia, K., Zamboni, E., Rua, C., Goncalves, N. R., Kemper, V., Ng, A. K. T., Rodgers, C. T., Williams, G., Goebel, R., & Kourtzi, Z. (2021). A protocol for ultra-high field laminar fMRI in the human brain. STAR Protocols, 2(2), 100415.

Jigo, M., Gong, M., & Liu, T. (2018). Neural determinants of task performance during feature-based attention in human cortex. eNeuro, 5(1), ENEURO.0375-17.2018.

Kerzel, D. (2019). The precision of attentional selection is far worse than the precision of the underlying memory representation. Cognition, 186, 20–31.

Konen, C. S., & Kastner, S. (2008). Two hierarchically organized neural systems for object information in human visual cortex. Nature Neuroscience, 11(2), 224–231.

Leshinskaya, A., & Caramazza, A. (2015). Abstract categories of functions in anterior parietal lobe. Neuropsychologia, 76, 27–40.

Liu, T. (2019). Feature-based attention: Effects and control. Current Opinion in Psychology, 29, 187–192.

Liu, T., Fang, M. W. H., & Saba-Sadiya, S. (2023). Adaptive visual selection in feature space. Psychonomic Bulletin & Review, 30(3), 994–1003.

Liu, T., Hospadaruk, L., Zhu, D. C., & Gardner, J. L. (2011). Feature-specific attentional priority signals in human cortex. Journal of Neuroscience, 31(12), 4484–4495.

Liu, T., & Hou, Y. (2013). A hierarchy of attentional priority signals in human frontoparietal cortex. Journal of Neuroscience, 33(42), 16606–16616.

Martinez-Trujillo, J. (2022). Visual attention in the prefrontal cortex. Annual Review of Vision Science, 8(1), 407–425.

Meyyappan, S., Rajan, A., Mangun, G. R., & Ding, M. (2021). Role of inferior frontal junction (IFJ) in the control of feature versus spatial attention. Journal of Neuroscience, 41(38), 8065–8074.

Muhle-Karbe, P. S., Andres, M., & Brass, M. (2014). Transcranial magnetic stimulation dissociates prefrontal and parietal contributions to task preparation. Journal of Neuroscience, 34(37), 12481–12489.

Muhle-Karbe, P. S., Derrfuss, J., Lynn, M. T., Neubert, F. X., Fox, P. T., Brass, M., & Eickhoff, S. B. (2016). Co-activation-based parcellation of the lateral prefrontal cortex delineates the inferior frontal junction area. Cerebral Cortex, 26(5), 2225–2241.

Muhle-Karbe, P. S., Duncan, J., De Baene, W., Mitchell, D. J., & Brass, M. (2017). Neural coding for instruction-based task sets in human frontoparietal and visual cortex. Cerebral Cortex, 27(3), 1891–1905.

Muhle-Karbe, P. S., Jiang, J., & Egner, T. (2018). Causal evidence for learning-dependent frontal lobe contributions to cognitive control. Journal of Neuroscience, 38(4), 962–973.

Navalpakkam, V., & Itti, L. (2007). Search goal tunes visual features optimally. Neuron, 53(4), 605–617.

Nichols, T. E., & Holmes, A. P. (2002). Nonparametric permutation tests for functional neuroimaging: A primer with examples. Human Brain Mapping, 15(1), 1–25.

Nyffeler, T., Wurtz, P., Lüscher, H.-R., Hess, C. W., Senn, W., Pflugshaupt, T., von Wartburg, R., Lüthi, M., & Müri, R. M. (2006). Repetitive TMS over the human oculomotor cortex: Comparison of 1-Hz and theta burst stimulation. Neuroscience Letters, 409(1), 57–60.

Paus, T. (1996). Location and function of the human frontal eye-field: A selective review. Neuropsychologia, 34(6), 475–483.

Peng, X., Sereno, M. E., Silva, A. K., Lehky, S. R., & Sereno, A. B. (2008). Shape selectivity in primate frontal eye field. Journal of Neurophysiology, 100(2), 796–814.

Pollack, I., & Norman, D. A. (1964). A non-parametric analysis of recognition experiments. Psychonomic Science, 1(1–12), 125–126.

Reynolds, J. H., & Chelazzi, L. (2004). Attentional modulation of visual processing. Annual Review of Neuroscience, 27(1), 611–647.

Robertson, E. M., Théoret, H., & Pascual-Leone, A. (2003). Studies in cognition: The problems solved and created by transcranial magnetic stimulation. Journal of Cognitive Neuroscience, 15(7), 948–960.

Schenkluhn, B., Ruff, C. C., Heinen, K., & Chambers, C. D. (2008). Parietal stimulation decouples spatial and feature-based attention. Journal of Neuroscience, 28(44), 11106– 11110.

Scolari, M., Seidl-Rathkopf, K. N., & Kastner, S. (2015). Functions of the human frontoparietal attention network: Evidence from neuroimaging. Current Opinion in Behavioral Sciences, 1, 32–39.

Sereno, M. I., Dale, A. M., Reppas, J. B., Kwong, K. K., Belliveau, J. W., Brady, T. J., Rosen, B. R., & Tootell, R. B. H. (1995). Borders of multiple visual areas in humans revealed by functional magnetic resonance imaging. Science, 268(5212), 889–893.

Siebner, H. R., Hartwigsen, G., Kassuba, T., & Rothwell, J. C. (2009). How does transcranial magnetic stimulation modify neuronal activity in the brain? Implications for studies of cognition. Cortex, 45(9), 1035–1042.

Soyuhos, O., & Baldauf, D. (2023). Functional connectivity fingerprints of the frontal eye field and inferior frontal junction suggest spatial versus nonspatial processing in the prefrontal cortex. European Journal of Neuroscience, 57(7), 1114–1140.

Stanislaw, H., & Todorov, N. (1999). Calculation of signal detection theory measures. Behavior Research Methods, Instruments, & Computers, 31(1), 137–149.

Stewart, L. M., Walsh, V., & Rothwell, J. C. (2001). Motor and phosphene thresholds: A transcranial magnetic stimulation correlation study. Neuropsychologia, 39(4), 415–419.

Wagenmakers, E.-J. (2007). A practical solution to the pervasive problems of p values. Psychonomic Bulletin & Review, 14(5), 779–804.

Wallis, J. D., Anderson, K. C., & Miller, E. K. (2001). Single neurons in prefrontal cortex encode abstract rules. Nature, 411(6840), 953–956.

Wolfe, J. M. (1994). Guided Search 2.0: A revised model of visual search. Psychonomic Bulletin & Review, 1(2), 202–238.

Wolfe, J. M. (2021). Guided Search 6.0: An updated model of visual search. Psychonomic Bulletin & Review, 28(4), 1060–1092.

Yu, X., Hanks, T. D., & Geng, J. J. (2022). Attentional guidance and match decisions rely on different template information during visual search. Psychological Science, 33(1), 105– 120.

Yu, X., Zhou, Z., Becker, S. I., Boettcher, S. E. P., & Geng, J. J. (2023). Good-enough attentional guidance. Trends in Cognitive Sciences, 27(4), 391–403.

Zanto, T. P., Rubens, M. T., Bollinger, J., & Gazzaley, A. (2010). Top-down modulation of visual feature processing: The role of the inferior frontal junction. NeuroImage, 53(2), 736–745.

Zanto, T. P., Rubens, M. T., Thangavel, A., & Gazzaley, A. (2011). Causal role of the prefrontal cortex in top-down modulation of visual processing and working memory. Nature Neuroscience, 14(5), 656–661.

Zhang, X., Mlynaryk, N., Ahmed, S., Japee, S., & Ungerleider, L. G. (2018). The role of inferior frontal junction in controlling the spatially global effect of feature-based attention in human visual areas. PLOS Biology, 16(6), Article e2005399.

