## Supplementary Information for "Causal evidence for distinct neural control of selection precision in feature-based attention"

**Table of Contents**

**Supplementary Methods**

**Supplementary Results**

**Table S1. TMS effects measured by hit rate minus false alarm rate, and d’**

**Fig S1. Effect of TMS on response criterion across experiments.**

**Supplementary Methods**

MRI data acquisition

Data were collected at Michigan State University (East Lansing, USA) and Zhejiang University (Hangzhou, China). At both study sites, participants underwent high-resolution T1-weighted anatomical imaging, T2*-weighted functional MRI, and acquisition of a 2D T1-weighted image matched to the functional scan prescription to facilitate coregistration with the high-resolution anatomical image. Imaging was performed on a GE 3 T Signa HDx scanner with an eight-channel head coil at Michigan State University and a Siemens MAGNETOM Prisma 3 T scanner with a 20-channel head coil at Zhejiang University. The T1-weighted images were acquired using a magnetization-prepared rapid acquisition gradient-echo sequence (Michigan State University: 256 × 256 mm field of view, 180 sagittal slices, 1-mm isotropic voxels; Zhejiang University: 240 × 240 mm field of view, 208 sagittal slices, 0.9-mm isotropic voxels). Functional images were acquired using a T2*-weighted echo-planar imaging sequence (Michigan State University: TR = 2.2 s, TE = 30 ms, flip angle = 78°, 64 × 64 matrix, 3 × 3 × 4-mm voxels, 30 axial slices; Zhejiang University: TR = 2 s, TE = 34 ms, flip angle = 50°, 80 × 80 matrix, 3 × 3 × 3-mm voxels, 46 slices). The matched 2D T1-weighted images had voxel dimensions of 0.75 × 0.75 × 4 mm at Michigan State University and 0.8 × 0.8 × 3 mm at Zhejiang University. Functional images were acquired with interleaved slice ordering and no gap at both sites.

Preprocessing and alignment of functional data

Data analyses were performed using mrTools (Gardner et al., 2018) and custom code in Matlab. For each run, functional data were preprocessed with head motion correction, linear detrending and temporal high-pass filtering at 0.01 Hz. Data were converted to percentage signal change by dividing the time course of each voxel by its mean signal in each run. We concatenated the 6 runs of the attention task. For each participant, we acquired high-resolution T1-weighted anatomical images, T2*-weighted echo-planar functional images and a 2D T1-weighted anatomical image for aligning functional data to high-resolution anatomical data.

**Supplementary Results**

Replication of main findings using other performance metrics

To assess the robustness of our findings reported in the main text, we re-analyzed data using two alternative metrics: hit rate minus false alarm rate, and d’ ([z(H) – z(F)]). The results were highly similar to those obtained using A’ (Table S1). For d’, when the hit rate or false alarm rate reached the ceiling or floor level (1 or 0), it was replaced with 1-1/2N_signal_ or 1/2N_noise_ (Macmillan & Kaplan, 1985).

Table S1. Results of two-way repeated-measures ANOVA (selection precision × stimulation period) on hit rate – false alarm rate, and d’ for each stimulation site, and of two-way mixed ANOVA (selection precision × stimulation site) comparing pre-stimulation to post-stimulation changes in performance.

| *Dependent variable: Hit rate – false alarm rate* | | | |
| --- | --- | --- | --- |
|  | Selection precision | Stimulation period | Interaction effect |
| pIPS | F(1,17) = 0.007, p = 0.935 | F(1,17) = 12.50, p = 0.003 | F(1,17) = 8.75, p = 0.009 |
| aIPS | F(1,17) = 1.18, p = 0.293 | F(1,17) = 12.02, p = 0.003 | F(1,17) = 0.04, p = 0.849 |
| IFJ | F(1,17) = 0.28, p = 0.602 | F(1,17) = 12.10, p = 0.003 | F(1,17) = 10.59, p = 0.005 |
| FEF | F(1,17) = 0.04, p = 0.839 | F(1,17) = 15.59, p = 0.001 | F(1,17) = 0.013, p = 0.909 |
| Cross-site comparisons (mixed ANOVA; n = 18 per site) | | | F(3,68) = 2.96, p = 0.038 |
| *Dependent variable: d’* | | | |
|  | Selection precision | Stimulation period | Interaction effect |
| pIPS | F(1,17) = 0.84, p = 0.374 | F(1,17) = 7.81, p = 0.012 | F(1,17) = 5.96, p = 0.026 |
| aIPS | F(1,17) = 1.16, p = 0.297 | F(1,17) = 5.21, p = 0.036 | F(1,17) = 0.03, p = 0.860 |
| IFJ | F(1,17) = 3.44, p = 0.081 | F(1,17) = 5.74, p = 0.028 | F(1,17) = 12.60, p = 0.002 |
| FEF | F(1,17) = 3.37, p = 0.084 | F(1,17) = 4.88, p = 0.041 | F(1,17) = 0.01, p = 0.911 |
| Cross-site comparisons (mixed ANOVA; n = 18 per site) | | | F(3,68) = 2.85, p = 0.044 |

Results of response criterion

To examine whether TMS had an influence on response criterion, we calculated C (C = -0.5 × [z(H) + z(F)]) before and after TMS. Across stimulation sites, participants showed a shift toward a more conservative response criterion from pre- to post-stimulation (Figure S1). The main effect of stimulation period was significant for pIPS (p = .041), aIPS (p = .049), and FEF (p = .021), and was a marginally significant effect for IFJ (p = .071). However, the stimulation period × selection precision interaction was not significant at any site (all ps > .170), indicating that changes in response criterion did not differ reliably between selection precision conditions. Notably, a similar shift was also observed in the sham condition, where the main effect of stimulation period was marginal (p = .079). This pattern suggests that the overall change in response strategy may reflect nonspecific session-related factors, such as repeated testing. This small drift in response criterion might be an interesting result itself, but it is not the focus of the present study, and importantly, it does not detract from the main conclusion that TMS led to changes in sensitivity rather than differential shifts in response bias across selection precision conditions.

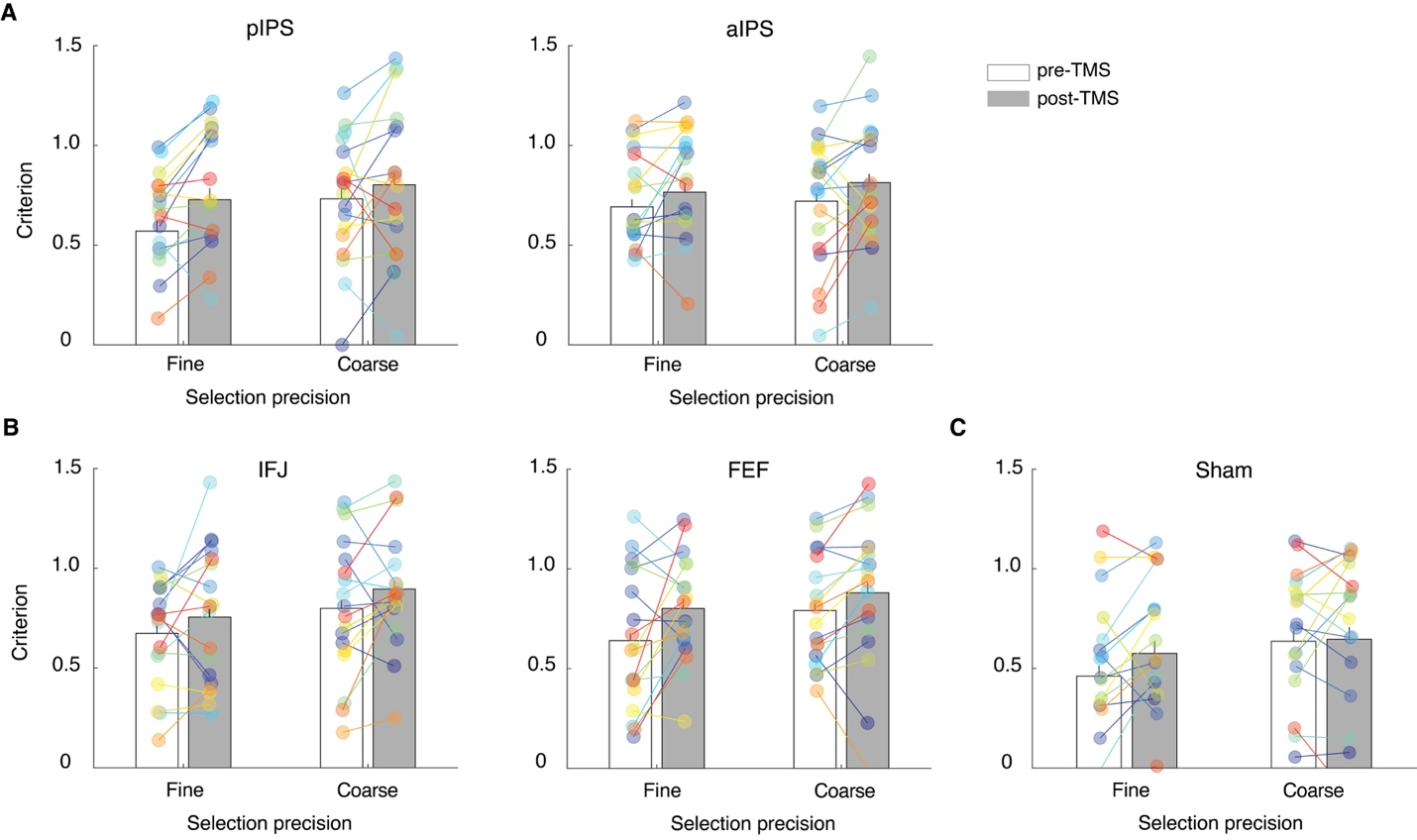
Figure S1. Criterion across experiments. (A) parietal ROIs, (B) frontal ROIs and (C) sham stimulation. Each colored dot represents one participant. Error bars are within-subject SEM.

References

Gardner, J. L., Merriam, E. P., Schluppeck, D., Besle, J., & Heeger, D. J. (2018). mrTools:

Analysis and visualization package for functional magnetic resonance imaging data (Version 4.7) [Computer software]. Zenodo.

Macmillan, N. A., & Kaplan, H. L. (1985). Detection theory analysis of group data: Estimating

sensitivity from average hit and false-alarm rates. Psychological Bulletin, 98(1), 185–199.
